# Effects of vibrotactile stimulation timing on upper-limb reaching kinematics in healthy adults

**DOI:** 10.64898/2026.12.17.774890

**Authors:** Walaa Ayyad, Alexandra Schmitz, Kevin Schmitz, Mazen Al Borno

**Author notes:** Correspondence to: Walaa Ayyad.

## Abstract

Vibrotactile stimulation may influence reaching kinematics depending on stimulation timing and the targeted muscle. We investigated the timing-dependent effects of biceps and triceps stimulation during reaching movements in healthy adults. We found that biceps stimulation in the decelerative phase of the reach promotes braking compared to baseline (no stimulation) or stimulation applied in the accelerative early phase of the reach. Triceps stimulation during the accelerative phase of the reach did not consistently affect peak speed, but stimulation during deceleration tended to increase movement duration and reduce braking. These findings highlight muscle- and timing-dependent kinematic responses to vibrotactile stimulation, particularly in the decelerative phase of the reach where feedback control is significant, and support further investigation into vibrotactile stimulation to modulate movement.

## Introduction

The sensory input related to contact, motion, and bodily states via cutaneous and kinesthetic sensory channels is known as haptic feedback, which is gaining importance in the fields of wearable interfaces, rehabilitative techniques, and human-machine interactions [1]. Vibrotactile stimulation is a form of haptic feedback where actuators can be easily incorporated into wearable devices to provide sensory inputs without physically restricting motion. Previously developed systems were designed to enhance motor performance and learning [2–4] and provide error information and trajectory guidance through vibrotactile stimuli [5].

In goal-directed movements of the upper limbs, vibrotactile input can affect both the accuracy and the online control of movements. Previous studies demonstrated that vibrotactile feedback conveying hand-position information reduced drift and improved reaching accuracy and precision [6,7], while extended training further improved the accuracy and efficiency of vibrotactile-guided reaching [8]. Vibrotactile feedback has been studied in stroke patients, where proprioceptive impairment may limit their ability to perform closed-loop control of upper limb movements. Temporary use of vibrotactile kinesthetic feedback showed promise for assisting reaching after stroke [9], while 3D vibrotactile feedback devices were later investigated for improving reach-to-grasp kinematics [10,11]. Vibrotactile feedback did not always lead to improved performance. For instance, position- and velocity-based vibrotactile feedback did not improve the control of a virtual prosthetic arm as compared to visual feedback alone [12].

These mixed findings highlight the importance of the stimulation parameters, such as vibration location, intensity, frequency, and timing on movement. Vibrotactile perception depends on the location of the stimulus on the body, stimulation parameters, and the participants’ characteristics (e.g., age) [13,14]. There is an important need to identify stimulation parameters that provide predictable motor responses before optimizing vibrotactile devices.

One factor that should be considered is the relationship between vibration and proprioceptive processing. Proprioception information regarding limb position, limb movement, and limb muscle forces is conveyed from muscle spindles and other mechanoreceptors [15]. The application of muscle and tendon vibrations has been shown to distort proprioceptive signals and generate predictable illusions of limb position and limb movement [16,17]. Prior studies showed that vibrations of the biceps and triceps muscles could influence the perception and endpoints of elbow movements [17,18]. More recent studies have found that biceps and triceps muscle vibrations, when used in reaching tasks, evoke task-related corrections, indicating that such vibrations affect feedback control systems through their distortions of proprioceptive input [19].

The effects of the stimulation could be critically dependent on its timing relative to the performance of the movement. During goal-directed reaching tasks, the hand will accelerate to a maximal velocity and then decelerate as it gets close to the target, following a bell-shaped velocity profile [20]. The process of executing a movement represents an evolving set of interactions among planning, feedforward control signals, and feedback corrections. The theoretical framework of optimal feedback control suggests that sensory processing depends on the relevance of the incoming information to the task [21]. As such, stimulation that is applied while the limb is accelerating towards the target may interact with motor control processes in a different way than stimulation applied while the limb is decelerating. Some evidence consistent with this distinction comes from a previous sequential-reaching study, in which vibrotactile feedback delivered upon reaching the first target was associated with shorter time after peak velocity during the second movement segment, while peak velocity and time to peak velocity were not significantly affected by feedback [22]. This pattern suggests that vibrotactile feedback may have a greater influence on late-stage movement corrections than on the initial generation of movement. These findings motivate our investigation of whether the effects of muscle vibration depend on the phase of the reach in which the stimulation is delivered.

Despite many contributions in the field of sensory augmentation with vibrotactile stimuli, the effect of muscle vibrations has been mostly considered from the point of view of either perception or the reaction to a perturbation. The effects of discrete stimulation delivered to specific muscles of the upper arm at particular times during reaching movement have not been previously investigated. In this study, we investigated the effects of biceps and triceps stimulation during the accelerative, decelerative, and stabilization phases of the reach. We hypothesized that reaching kinematics would vary with stimulation timing and that the magnitude and direction of these responses would differ between biceps and triceps stimulation, consistent with their roles in reach. More specifically, we hypothesized that biceps stimulation in the decelerative phase of the reach would promote braking movements, assessed by shorter peak-to-end durations. In contrast, triceps stimulation during deceleration would produce longer peak-to-end durations. During reach acceleration, we hypothesized that triceps stimulation would produce faster movements with higher peak speeds, while biceps stimulation would have the opposite effect.

## Results

Three experiments were conducted to investigate the effects of vibrotactile stimulation timing and muscle on forward-reaching kinematics. Experiments 1 and 2 examined timing-dependent effects of biceps and triceps stimulation, respectively, while Experiment 3 evaluated selected stimulation timings for both muscles, including comparisons with an unstimulated baseline. The following sections present the biceps and triceps findings across the three experiments, with detailed statistical comparisons and robustness analyses.

### Experiment 1: Biceps stimulation experiment

We first examined whether the effect of biceps stimulation depended on stimulation timing. We applied biceps stimulation 250 ms, 330 ms, and 480 ms after reach onset. Based on the logged stimulation-onset times (Fig. 1), the 250 ms and 330 ms conditions occurred on average before and shortly after peak hand speed, although the relative timing varied across individual trials (Fig. 1c). Peak speed remained similar across the 250 ms, 330 ms, and 480 ms conditions (1.50 ± 0.49, 1.50 ± 0.40, and 1.51 ± 0.43 m/s, respectively; Fig. 2a), with no statistically significant differences between conditions after FDR correction (all P_adj_ ≥ 0.7421; Supplementary Table S1).

**Fig. 1.**
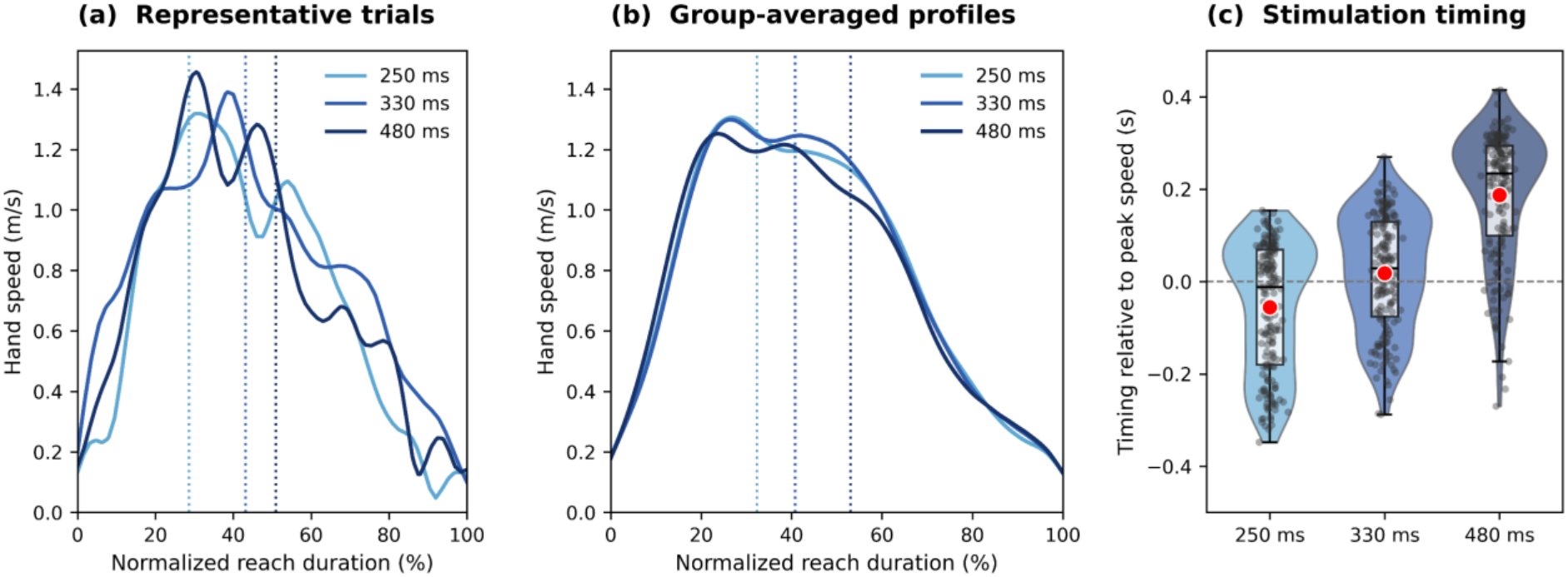
Biceps stimulation timing relative to the reaching movement. **(a)** Representative single-trial (i.e., single reaching movement) hand-speed profiles for the 250, 330, and 480 ms stimulation conditions from a representative participant. Dotted vertical lines indicate the logged vibration-onset times for the corresponding trials. **(b)** Group-averaged hand-speed profiles across analyzed trials for each stimulation condition; dotted vertical lines indicate the mean logged vibration-onset position within the normalized reach. **(c)** Distribution of logged stimulation-onset times relative to peak hand speed. Negative values indicate stimulation before peak speed, whereas positive values indicate stimulation after peak speed. Violin plots show trial-level distributions with overlaid boxplots and individual observations; red dots indicate pooled trial means.

**Fig. 2.**
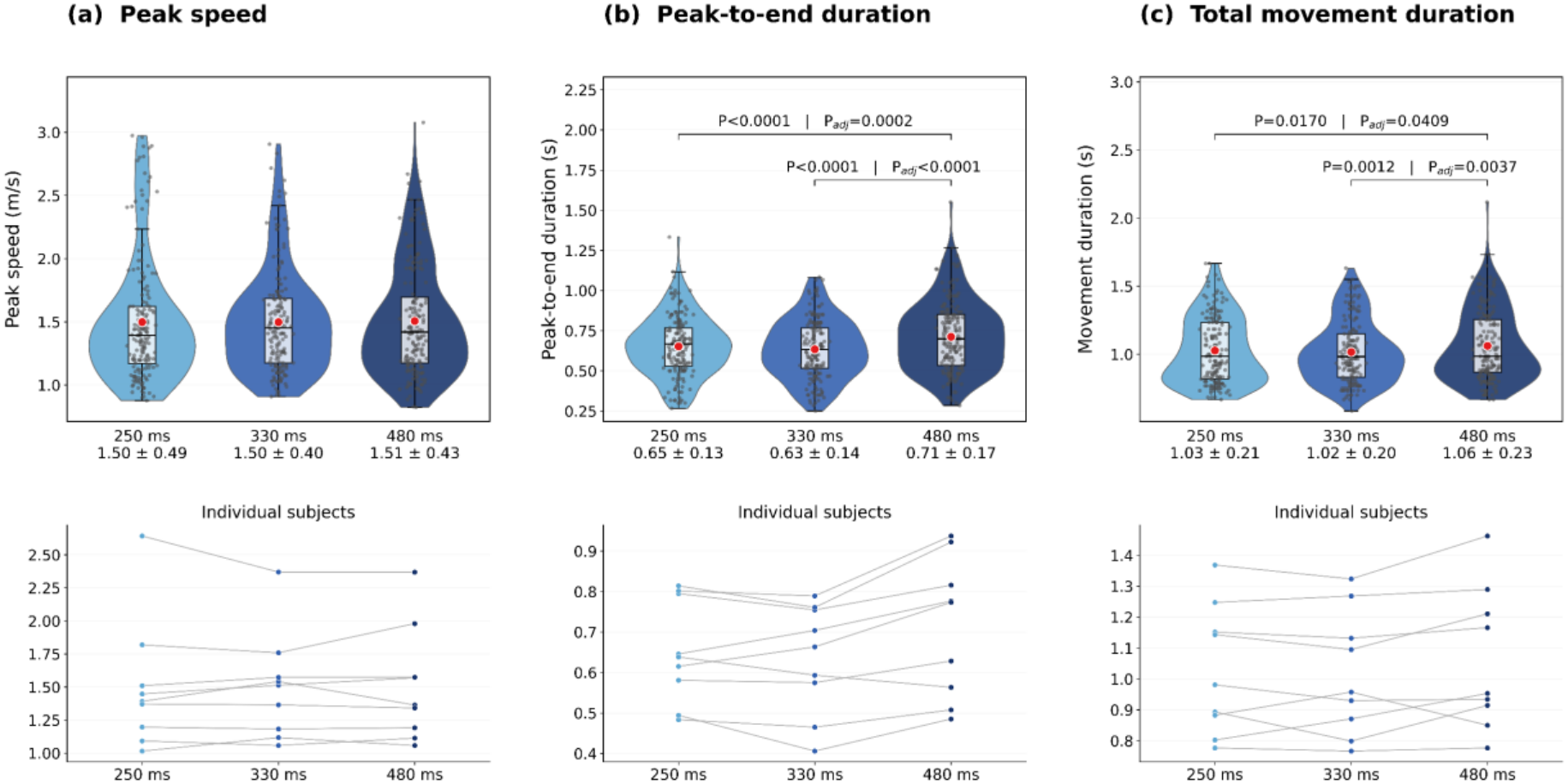
Timing-dependent effects of biceps stimulation on key kinematic outcomes in Experiment 1. **(a)** Peak speed, **(b)** peak-to-end duration, and **(c)** total movement duration across the 250, 330, and 480 ms stimulation conditions (9 participants, 539 trials). Upper panels show trial-level distributions using violin plots, boxplots, and individual observations, with red circles indicating the means of participant-level condition means. Lower panels show individual participant means, with gray lines connecting observations from the same participant across conditions. Light, medium, and dark blue represent 250, 330, and 480 ms stimulation, respectively. Brackets indicate significant planned contrasts from order-adjusted linear mixed-effects models. Annotations report raw P values (P) and FDR-corrected values (P_adj_). Participant directional consistency and LOSO robustness results are provided in Supplementary Table S1.

In contrast, significant timing-dependent differences were observed in peak-to-end duration, that is, the time interval from peak hand speed to the movement offset. Compared with the stimulation at 480 ms (0.71 ± 0.17 s), peak-to-end duration was shorter at both 250 ms (0.65 ± 0.13 s; estimated difference = −0.061 s, 95% CI [−0.091, −0.031], P < 0.0001, P_adj_ = 0.0002) and 330 ms (0.63 ± 0.14 s; estimated difference = −0.079 s, 95% CI [−0.109, −0.049], P < 0.0001, P_adj_ < 0.0001; Fig. 2b).

Total movement duration (the time interval from movement onset to movement offset) showed the same pattern, with shorter durations at both 250 ms (1.03 ± 0.21 s; estimated difference = −0.036 s, 95% CI [−0.065, −0.006], P = 0.0170, P_adj_ = 0.0409) and 330 ms (1.02 ± 0.20 s; estimated difference = −0.049 s, 95% CI [−0.078, −0.019], P = 0.0012, P_adj_ = 0.0037) compared with 480 ms (1.06 ± 0.23 s; Fig. 2c).

### Experiment 2: Triceps stimulation experiment

We examined whether the effects of triceps stimulation on reaching kinematics depended on stimulation timing. Peak-to-end duration was shorter at 100 ms (0.61 ± 0.20 s) than at 330 ms (0.64 ± 0.22 s; estimated difference = −0.030 s, 95% CI [−0.059, −0.001], P = 0.0422). However, this difference did not remain statistically significant after FDR correction (P_adj_ = 0.1012; Fig. 3a).

**Fig. 3.**
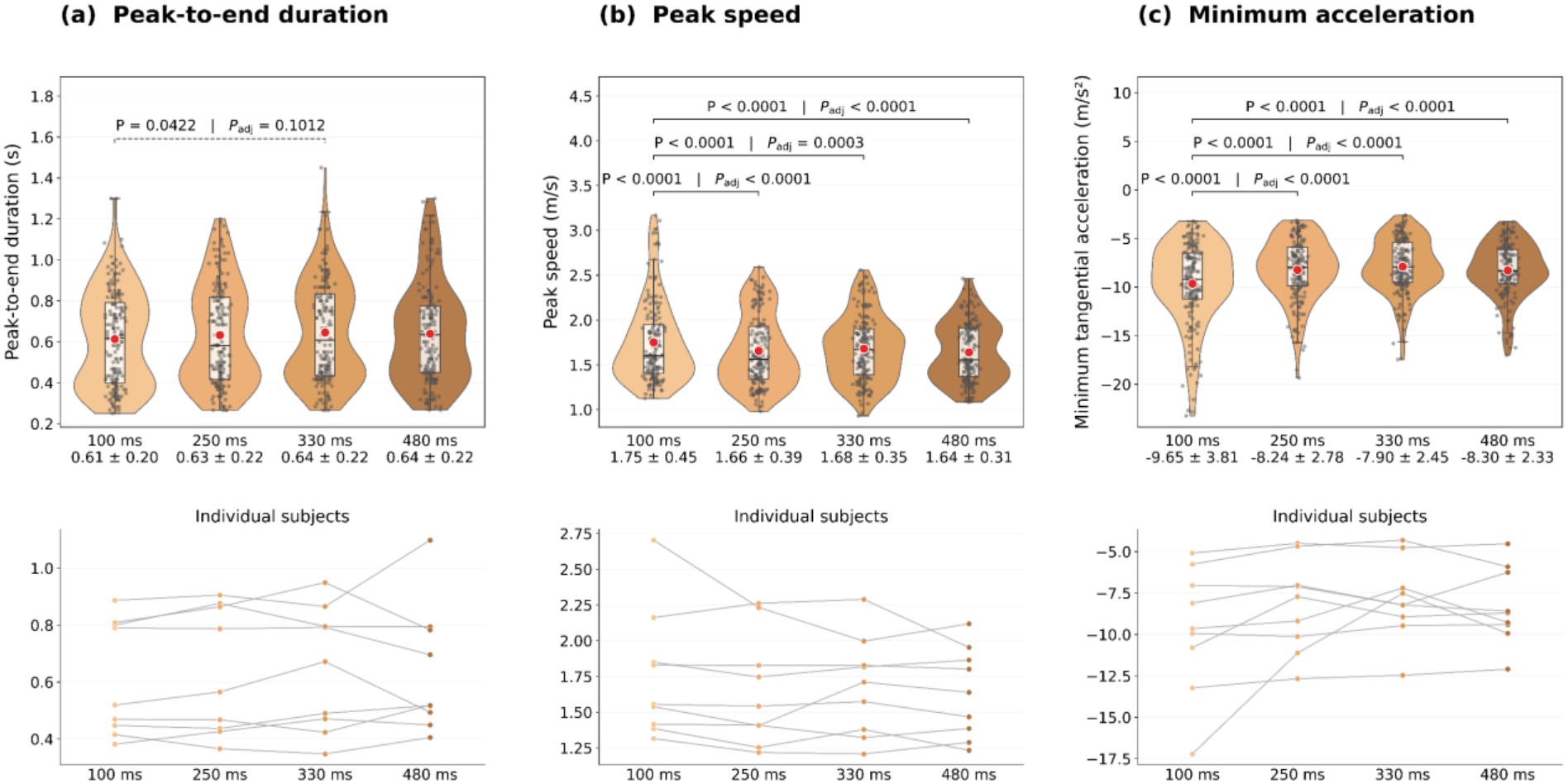
Timing-dependent effects of triceps stimulation on upper-limb reaching kinematics in Experiment 2. **(a)** Peak-to-end duration, **(b)** peak speed, and **(c)** minimum tangential acceleration across the 100, 250, 330, and 480 ms stimulation conditions (9 participants, 717 trials). Upper panels show trial-level distributions using violin plots, boxplots, and individual observations, with red circles indicating the means of participant-level condition means. Lower panels show individual participant means, with gray lines connecting observations from the same participant across conditions. Light-to-dark orange shades represent the 100, 250, 330, and 480 ms conditions, respectively. Brackets indicate planned contrasts from order-adjusted linear mixed-effects models. Solid brackets represent comparisons significant after BH-FDR correction, whereas dashed brackets indicate nominally significant comparisons that did not remain significant after correction. Participant directional consistency and LOSO robustness results are provided in Supplementary Table S2.

In contrast, peak speed was significantly higher at 100 ms (1.75 ± 0.45 m/s) than at 250 ms (1.66 ± 0.39 m/s), 330 ms (1.68 ± 0.35 m/s), and 480 ms (1.64 ± 0.31 m/s), with all P_adj_ ≤ 0.0003 (Fig. 3b). Similarly, minimum tangential acceleration was more negative at 100 ms (−9.65 ± 3.81 m/s²) than at 250 ms (−8.24 ± 2.78 m/s²), 330 ms (−7.90 ± 2.45 m/s²), and 480 ms (−8.30 ± 2.33 m/s²; all P_adj_ < 0.0001; Fig. 3c). Detailed estimates, confidence intervals, and participant-level robustness results are provided in Supplementary Table S2.

### Experiment 3: Validation experiment

#### Biceps stimulation validation

Experiment 3 evaluated biceps stimulation at 100 and 330 ms after movement onset, alongside an unstimulated baseline condition (i.e., reaching with the wearable vibrotactile stimulation shirt, but no stimulation was applied). This experiment allowed us to test whether biceps stimulation delivered early in the reach affected peak speed and subsequent movement kinematics relative to the unstimulated reaching.

Peak speed was similar at 100 ms (1.78 ± 0.74 m/s) and baseline (1.78 ± 0.76 m/s), with no statistically significant difference (estimated difference = −0.013 m/s, 95% CI [−0.054, 0.029], P = 0.5444, P_adj_ = 0.6222). Peak speed at 330 ms (1.81 ± 0.78 m/s) was significantly higher than at 100 ms (estimated difference = 0.075 m/s, 95% CI [0.033, 0.117], P = 0.0005, Padj = 0.0010) and baseline (estimated difference = 0.062 m/s, 95% CI [0.020, 0.104], P = 0.0036, P_adj_ = 0.0049; Fig. 4a).

**Fig. 4.**
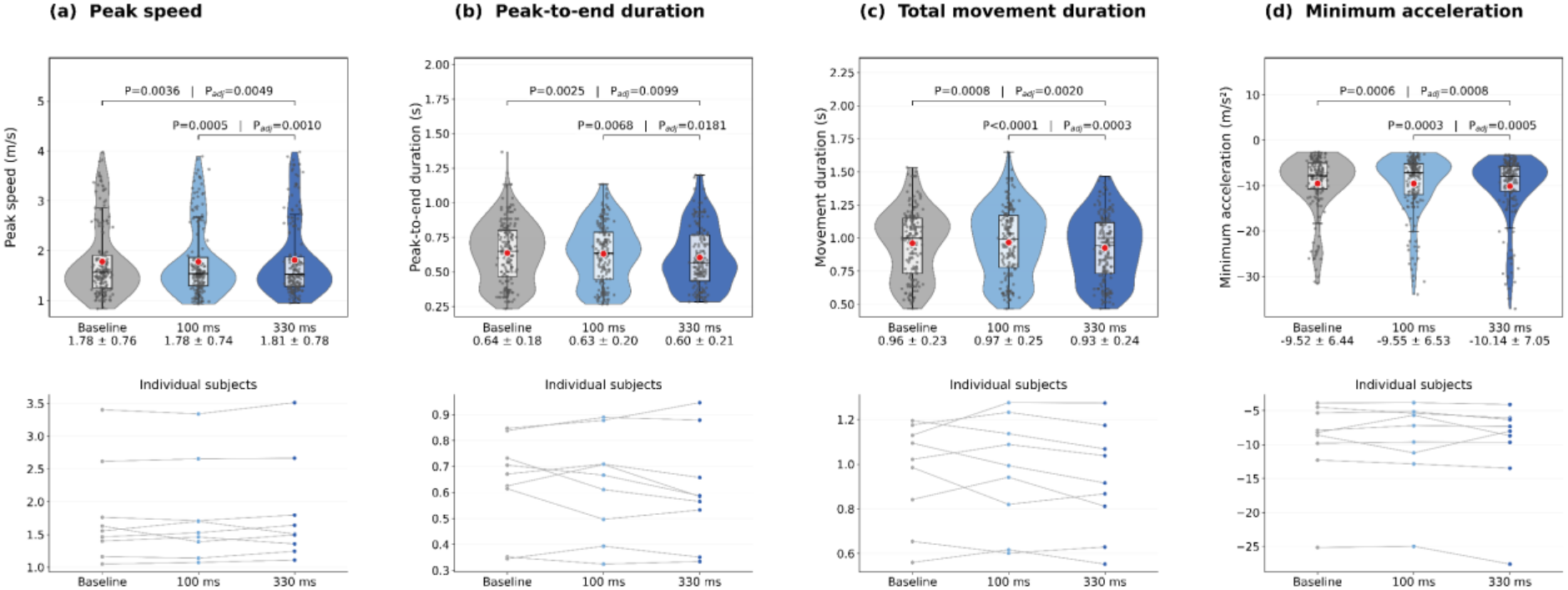
Effects of biceps stimulation timing on upper-limb reaching kinematics in Experiment 3. **(a)** Peak speed, **(b)** peak-to-end duration, **(c)** total movement duration, and **(d)** minimum tangential acceleration under baseline, 100 ms, and 330 ms stimulation conditions (9 participants, 540 trials). Upper panels show trial-level distributions using violin plots, boxplots, and individual observations, with red circles indicating the means of participant-level condition means. Lower panels show individual participant means, with gray lines connecting observations from the same participant across conditions. Gray, light blue, and dark blue represent baseline, 100 ms, and 330 ms stimulation, respectively. Brackets indicate significant planned contrasts from order-adjusted linear mixed-effects models fitted to all 900 trials across the five conditions in Experiment 3. Participant directional consistency and LOSO robustness results are provided in Supplementary Table S1.

Significant differences were also observed in the post-peak speed phase. Peak-to-end duration was shorter at 330 ms (0.60 ± 0.21 s) than at baseline (0.64 ± 0.18 s; estimated difference = −0.040 s, 95% CI [−0.065, −0.014], P = 0.0025, P_adj_ = 0.0099) and 100 ms (0.63 ± 0.20 s; estimated difference = −0.036 s, 95% CI [−0.061, −0.010], P = 0.0068, P_adj_ = 0.0181; Fig. 4b).

Total movement duration showed a similar pattern, with shorter duration at 330 ms (0.93 ± 0.24 s) than at baseline (0.96 ± 0.23 s; estimated difference = −0.046 s, 95% CI [−0.072, −0.019], P = 0.0008, P_adj_ = 0.0020) and 100 ms (0.97 ± 0.25 s; estimated difference = −0.054 s, 95% CI [−0.080, −0.027], P < 0.0001, P_adj_ = 0.0003; Fig. 4c). Minimum acceleration was also more negative at 330 ms (−10.14 ± 7.05 m/s²) than at baseline (−9.52 ± 6.44 m/s²; estimated difference = −0.958 m/s², 95% CI [−1.506, −0.409], P = 0.0006, P_adj_ = 0.0008) and 100 ms (−9.55 ± 6.53 m/s²; estimated difference = −1.028 m/s², 95% CI [−1.580, −0.475], P = 0.0003, P_adj_ = 0.0005; Fig. 4d). Additional analyses, including participant-level directional consistency and leave-one-subject-out (LOSO) robustness results are presented in Supplementary Results S1 and Supplementary Table S1.

#### Triceps stimulation validation

In Experiment 3, triceps stimulation showed a similar directional pattern in peak-to-end duration, with shorter duration at 100 ms (0.62 ± 0.18 s) than at 330 ms (0.65 ± 0.18 s; estimated difference = −0.028 s, 95% CI [−0.054, −0.003], P = 0.0283). As in Experiment 2, this difference did not remain statistically significant after FDR correction (P_adj_ = 0.0566; Fig. 5a).

**Fig. 5.**
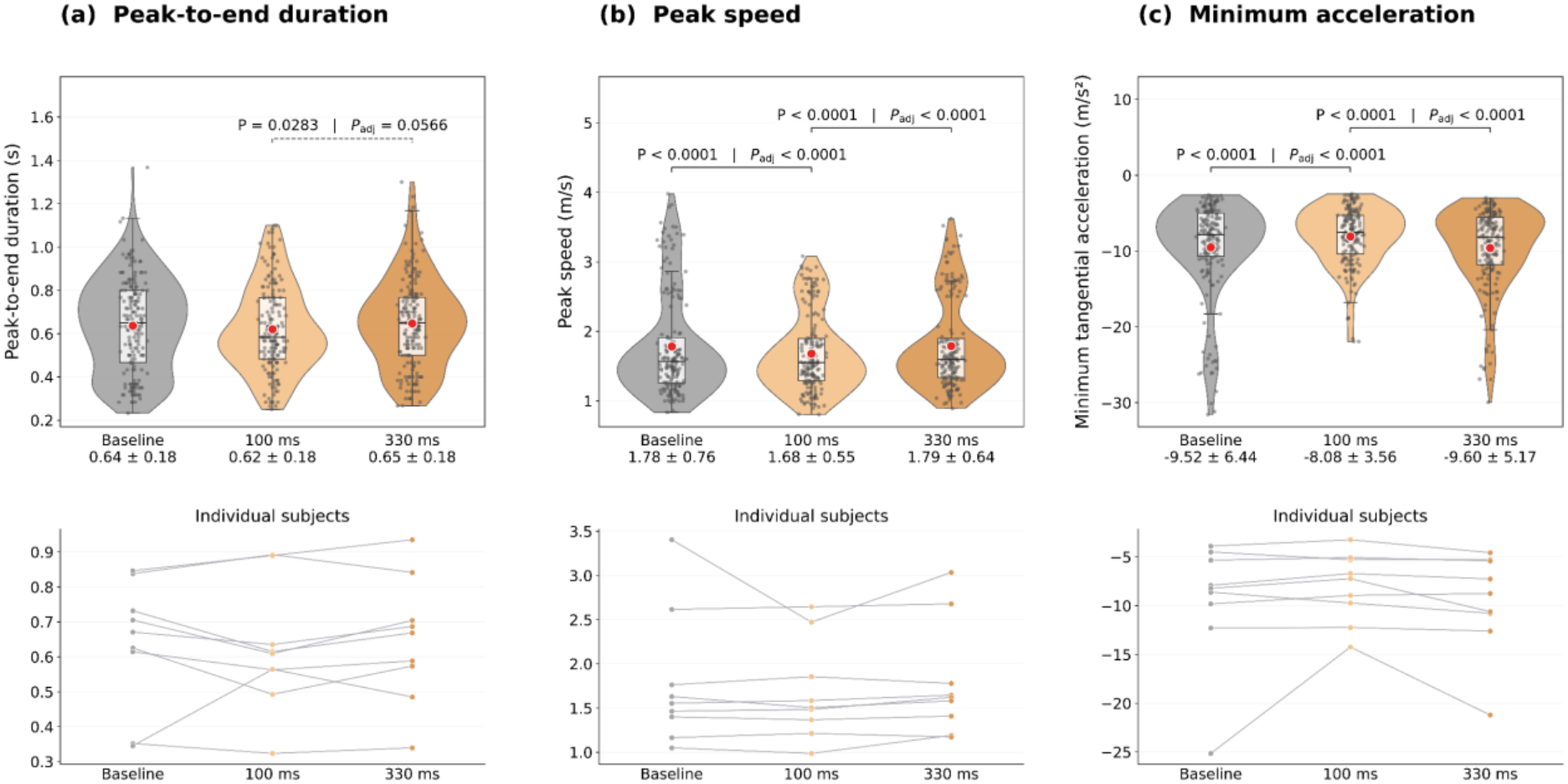
Effects of triceps stimulation timing on upper-limb reaching kinematics in Experiment 3. **(a)** Peak-to-end duration, **(b)** peak speed, and **(c)** minimum tangential acceleration under baseline, 100 ms, and 330 ms stimulation conditions (9 participants, 540 displayed trials). Upper panels show trial-level distributions using violin plots, boxplots, and individual observations, with red circles indicating the means of participant-level condition means. Lower panels show individual participant means, with gray lines connecting observations from the same participant across conditions. Gray, light orange, and dark orange represent baseline, 100 ms, and 330 ms stimulation, respectively. Brackets indicate planned contrasts from order-adjusted linear mixed-effects models fitted to all 900 trials across the five conditions in Experiment 3. Solid brackets represent comparisons significant after BH-FDR correction, whereas dashed brackets indicate nominally significant comparisons that did not remain significant after correction. Participant directional consistency and LOSO robustness results are provided in Supplementary Table S2.

In contrast, the peak-speed response differed from Experiment 2. Peak speed was significantly lower at 100 ms (1.68 ± 0.56 m/s) than at 330 ms (1.79 ± 0.64 m/s; estimated difference = −0.103 m/s, 95% CI [−0.144, −0.061], P < 0.0001, P_adj_ < 0.0001). Peak speed at 100 ms was also lower than baseline (1.78 ± 0.76 m/s; estimated difference = −0.104 m/s, 95% CI [−0.145, −0.062], P < 0.0001, P_adj_ < 0.0001; Fig. 5b).

Minimum acceleration was less negative at 100 ms (−8.08 ± 3.56 m/s²) than at 330 ms (−9.60 ± 5.17 m/s²; estimated difference = 1.432 m/s², 95% CI [0.888, 1.975], P < 0.0001, P_adj_ < 0.0001) and baseline (−9.52 ± 6.44 m/s²; estimated difference = 1.447 m/s², 95% CI [0.905, 1.990], P < 0.0001, P_adj_ < 0.0001; Fig. 5c). Additional analyses of time to peak speed and total movement duration, along with sensitivity analyses, are presented in Supplementary Results S2.

## Discussion

This study investigated the effects of muscle-specific vibrotactile stimulation timing on upper-limb kinematics during reaching movements. For biceps stimulation, the clearest effects were observed during the post-peak phase of reaching. In Experiment 1, stimulation at 250 and 330 ms was associated with shorter peak-to-end and total movement durations than stimulation at 480 ms, while peak speed remained largely unchanged. Based on the recorded stimulation-onset times, the 250 ms condition generally occurred shortly before peak speed, the 330 ms condition occurred shortly after peak speed, and the 480 ms condition occurred towards the end of the reach. This pattern suggests that biceps stimulation delivered shortly before or after peak speed may facilitate movement deceleration. However, because the timing of peak speed varied across participants and trials, the same stimulation time could occur at different phases of the reaching movement, making it difficult to identify the most effective stimulation timing relative to movement progression.

Experiment 3 provided further evidence of timing-dependent effects of biceps stimulation. Stimulation at 330 ms was associated with higher peak speed, shorter peak-to-end and total movement durations, and greater peak deceleration magnitude compared with both 100-ms stimulation and the unstimulated baseline. Unlike Experiment 1, where peak speed was not significantly affected, Experiment 3 showed differences in both peak speed and post-peak kinematics. Nevertheless, shorter peak-to-end duration emerged as a common timing-sensitive outcome across Experiments 1 and 3. The biomechanical role of the biceps provides a possible explanation for these findings. During forward reaching involving elbow extension, the biceps act as an antagonist to the elbow extensors and contribute to braking as the limb decelerates.

Previous electromyographic research identified biceps activity during the deceleration phase of reaching, supporting this braking-related role [23].

Previous work has demonstrated that biceps and triceps vibration can evoke task-dependent corrective responses during goal-directed reaching. In particular, vibration-evoked corrective forces consistent with elbow flexion during outward reaching have been reported [19]. This suggests that appropriately timed biceps vibration may influence braking-related motor responses through altered proprioceptive feedback, vibration-induced muscle contraction, or a combination of both, potentially contributing to the shorter peak-to-end durations observed in the present study. However, the higher peak speed observed at 330 ms in Experiment 3 may also contribute to the greater peak deceleration magnitude. Because muscle activation and joint moments were not directly measured, we cannot determine whether the observed kinematic changes resulted from altered proprioceptive feedback, increased muscle contraction, or both.

While the previous research [19] investigated task-dependent corrective responses to muscle vibration during reaching, the present study examined the effects of stimulation timing on reaching kinematics, and differences in the experimental conditions limit direct comparisons between the two studies.

For triceps stimulation, peak-to-end duration was longer at 330 ms than at 100 ms in Experiments 2 and 3. Although these differences were nominally significant, they did not remain significant after FDR correction. The triceps acts as an elbow extensor during forward reaching, contributing to limb acceleration. Hence, triceps activity early in the reach produces faster movements, while later activity can prolong the deceleration phase. This provides an interpretation of the directional pattern observed across Experiments 2 and 3 (Figs. 3a and 5a).

However, because muscle activation was not measured, the present findings do not establish that triceps vibration increased triceps contraction or reduced braking effectiveness. These findings can be considered alongside previous research demonstrating task-dependent corrective responses to triceps vibration during reaching [19], as well as improved movement smoothness and directness following triceps vibration during elbow-extension reaching in individuals with stroke [24].

Peak-speed responses to triceps stimulation were also inconsistent across experiments: stimulation at 100 ms was associated with higher and lower peak speeds in Experiments 2 and 3, respectively. Importantly, despite the opposite peak-speed responses, the condition associated with higher peak speed also exhibited greater peak deceleration magnitude in Experiments 2 and 3. This relationship is compatible with the characteristic acceleration and deceleration phases of goal-directed reaching described in classical movement-kinematics research, where higher reach velocities are associated with greater deceleration [25].

More broadly, the observed timing-dependent kinematic responses may involve interactions between vibration-induced proprioceptive input and ongoing motor control. Previous studies have shown that muscle vibration can modify perceived limb movement and position, providing a plausible sensory basis for timing-dependent changes in reaching kinematics [15,16]. During goal-directed reaching, predictive motor commands and sensory feedback contribute to movement execution, with feedback supporting online adjustments as the movement unfolds [21,26]. The present findings are compatible with timing-dependent modulation of sensorimotor responses. However, because muscle activation, proprioceptive afferent activity, and neural feedback processing were not directly measured, their individual contributions cannot be determined. We speculate that the reason we observe clearer effects of vibrotactile stimulation when it is applied post-peak velocity as opposed to pre-peak velocity is that the former is predominantly characterized by feedback control, while the latter is predominantly characterized by feedforward control, where proprioceptive input is downweighed.

An additional consideration is the relationship between programmed stimulation timing and actual movement progression. Although stimulation onset was scheduled relative to movement detection, participants varied in their time to peak speed and overall movement duration.

Consequently, a fixed stimulation onset time could occur before, shortly after, or after peak speed depending on the particular reach. This variability was apparent in the recorded biceps stimulation-onset distributions and may partly explain differences between experimental conditions and participants. Future systems could therefore investigate stimulation triggered relative to measured kinematic events rather than fixed stimulation onset times, allowing more direct evaluation of the importance of the movement phase.

Several limitations should be considered when interpreting these findings. First, all three experiments included nine participants each. Although linear mixed-effects models accounted for repeated trials within participants, the number of independent participants limits the generalizability of the results. Second, the experiments differed in their stimulation conditions, limiting direct cross-experiment comparisons. Third, the study relied on markerless motion capture and musculoskeletal modeling to estimate hand kinematics and joint motion. Despite consistent preprocessing procedures, uncertainties in motion reconstruction, filtering, and movement segmentation could influence the derived measures, particularly acceleration and jerk. Finally, the study did not directly measure muscle activation or proprioceptive responses, preventing identification of the physiological mechanisms underlying the observed differences.

Future investigations should include larger participant samples and direct comparisons of stimulation conditions across the same individuals. Combining kinematic analysis with electromyography and estimates of joint kinetics would also help clarify the interaction between vibration-induced sensory input and motor control. Furthermore, extending these investigations to individuals with neurological motor impairments could provide insight into the potential relevance of timing-dependent vibrotactile stimulation for upper-limb rehabilitation.

In conclusion, the present findings indicate that stimulation timing influences forward-reaching kinematics, with the clearest and most consistent differences observed in the deceleration phase, particularly for biceps stimulation. These findings support further investigation of stimulation timing and location as potentially important design parameters for wearable vibrotactile systems intended to influence upper-limb motor performance.

## Methods

### Participants and study overview

Experiments were conducted at the University of Colorado Anschutz Medical Campus, Aurora, Colorado. Participants were informed about the study objectives and experimental procedures, and written informed consent was obtained from each participant before data collection. A total of 17 unique healthy adults participated across the three experiments (mean age ± SD: 28.4 ± 6.3 years; 11 males and 6 females), with nine participants included in each experiment.

The overall experimental workflow is depicted in Supplementary Fig. S1. Following recruitment and informed consent, the experimental session began with OpenCap camera setup and calibration. Participants were then fitted with the vibrotactile shirt and wrist-mounted accelerometer and completed practice reaches to verify camera visibility, device placement, and task understanding. During the recorded trials, participants performed a forward-reaching movement to an imagined target with the right arm and then returned to a rest position. The recorded motion data were subsequently processed to identify the forward-reaching phase, compute kinematic outcomes, and compare stimulation timing conditions.

### Experimental setup and reaching task

The experimental setup consisted of a markerless motion-capture system based on OpenCap, a vibrotactile stimulation system, and a wrist-mounted accelerometer for real-time movement detection. Two iPhones mounted on tripods recorded the participant’s upper-limb motion from different viewpoints. Before data collection, the cameras were calibrated using a checkerboard positioned perpendicular to the floor (90°) within the motion-capture area and visible from both camera views (Fig. 6a). Two laptops were used during data collection: the first operated the OpenCap system, connected the two iPhones, performed camera calibration, and recorded the reaching task, while the second operated the vibrotactile stimulation system and recorded wrist-accelerometer data used for movement detection and stimulation control. Participants wore the vibrotactile stimulation shirt and wrist-mounted accelerometer during the reaching trials (Fig. 6b).

**Fig. 6.**
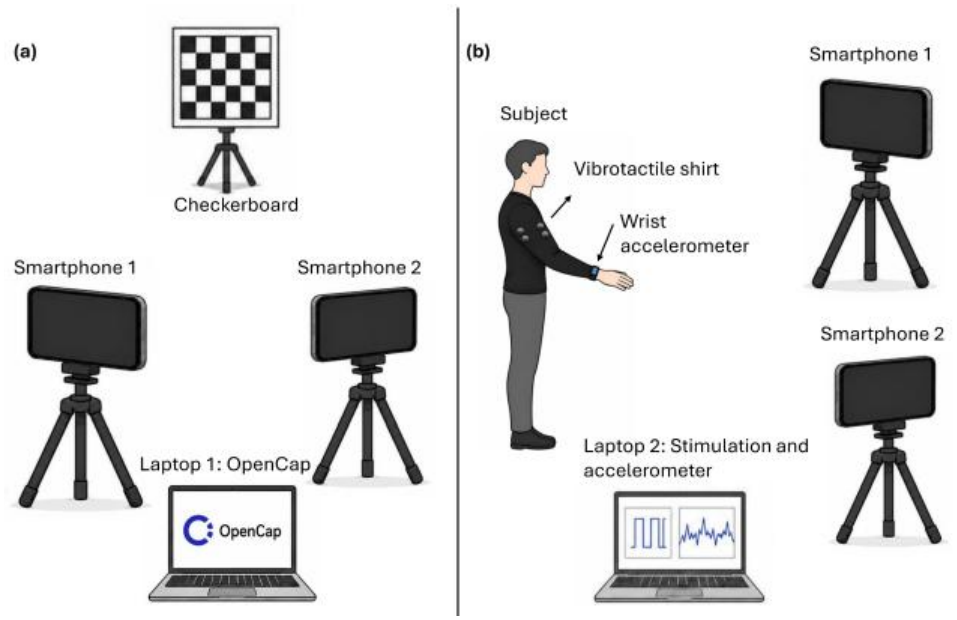
Experimental setup for the study. **(a)** OpenCap calibration setup showing two smartphones mounted on tripods and a checkerboard positioned within the motion-capture area for camera calibration. **(b)** Reaching-task setup showing the participant wearing the vibrotactile shirt and wrist-mounted accelerometer, with the second laptop used for stimulation control and accelerometer monitoring during the reaching trials.

Participant height and weight were entered into the OpenCap system before recording. Participants first assumed a neutral standing position for the musculoskeletal model calibration. Each reaching trial began from the standard anatomical position with both arms resting at the sides. Participants were instructed to perform a forward-reaching movement with the right arm toward a predefined target location, hold the reached position for approximately three seconds, and then return to the starting position (Supplementary Fig. S2). Participants completed five practice reaches before the recorded trials to verify camera visibility, device placement, and task understanding.

### Vibrotactile stimulation and Arduino-based control

The vibrotactile stimulation system consisted of a wearable shirt designed to deliver vibration to the participant’s right upper arm during the reaching task (Fig. 7). Two eccentric rotating mass vibration motors (PUI Audio HD-EMC1003-LW40-R) were positioned over the target muscle, either the biceps brachii or triceps brachii depending on the experimental protocol. The motors operated at 3.0 V and had a rated rotational speed of 12,000 RPM. Custom 3D-printed cases were used to secure the motors within the shirt and protect the electrical components.

**Fig. 7.**
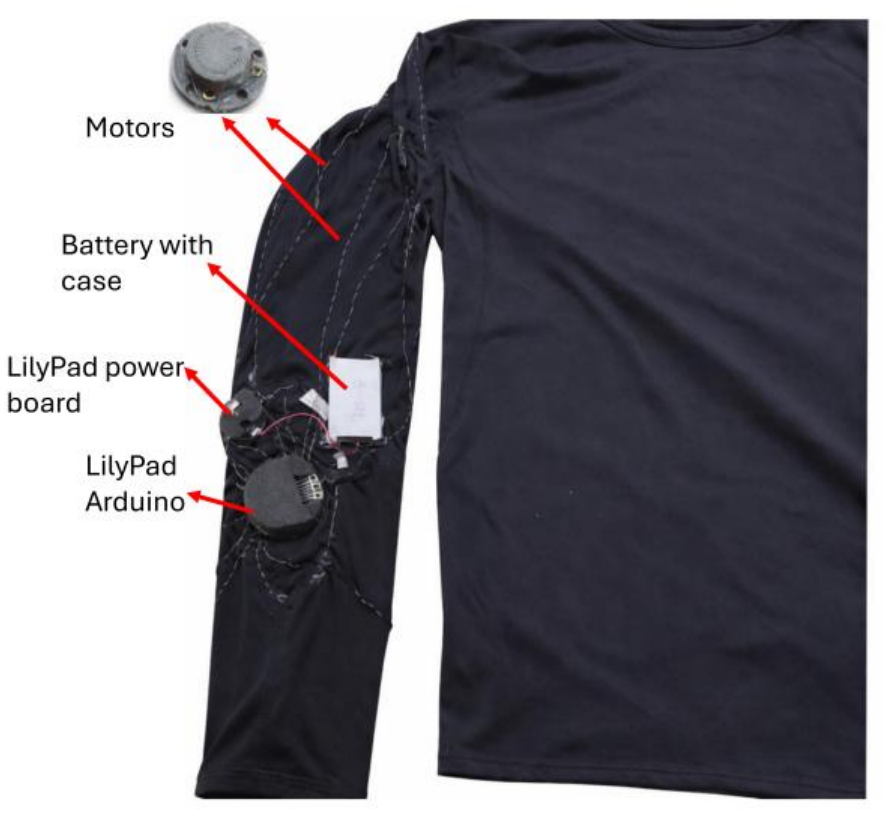
Vibrotactile stimulation shirt and integrated hardware. The wearable device incorporated four vibration motors positioned on the upper arm, a LilyPad Arduino microcontroller, LilyPad power board, and a rechargeable battery pack.

The system was controlled using a LilyPad Arduino microcontroller (SparkFun, Product ID 13342; operating range, 2.7–5.5 V), powered by a 3.7-V lithium-ion battery (SparkFun, PRT-1381) through a LilyPad power board (SparkFun, Product ID 11893). The power board supported battery charging up to 500 mA. During the experiments, the two motors were activated simultaneously for 150 ms at an 83% duty cycle, corresponding to the highest stimulation intensity that could be used based on the manufacturer specifications. During system calibration, vibration frequency was estimated from accelerometer recordings obtained from a sensor attached to the vibration motor using the Fourier transform.

A custom Arduino-based control system was used for real-time movement detection and stimulation delivery (Fig. 8). The system consisted of an Arduino Nano connected to an MPU6050 inertial measurement unit, a Python-based control interface, and a LilyPad Arduino connected to the vibration motors. The MPU6050 was secured to the dorsal midline of the wrist, with the accelerometer Y-axis oriented distally.

**Fig. 8.**
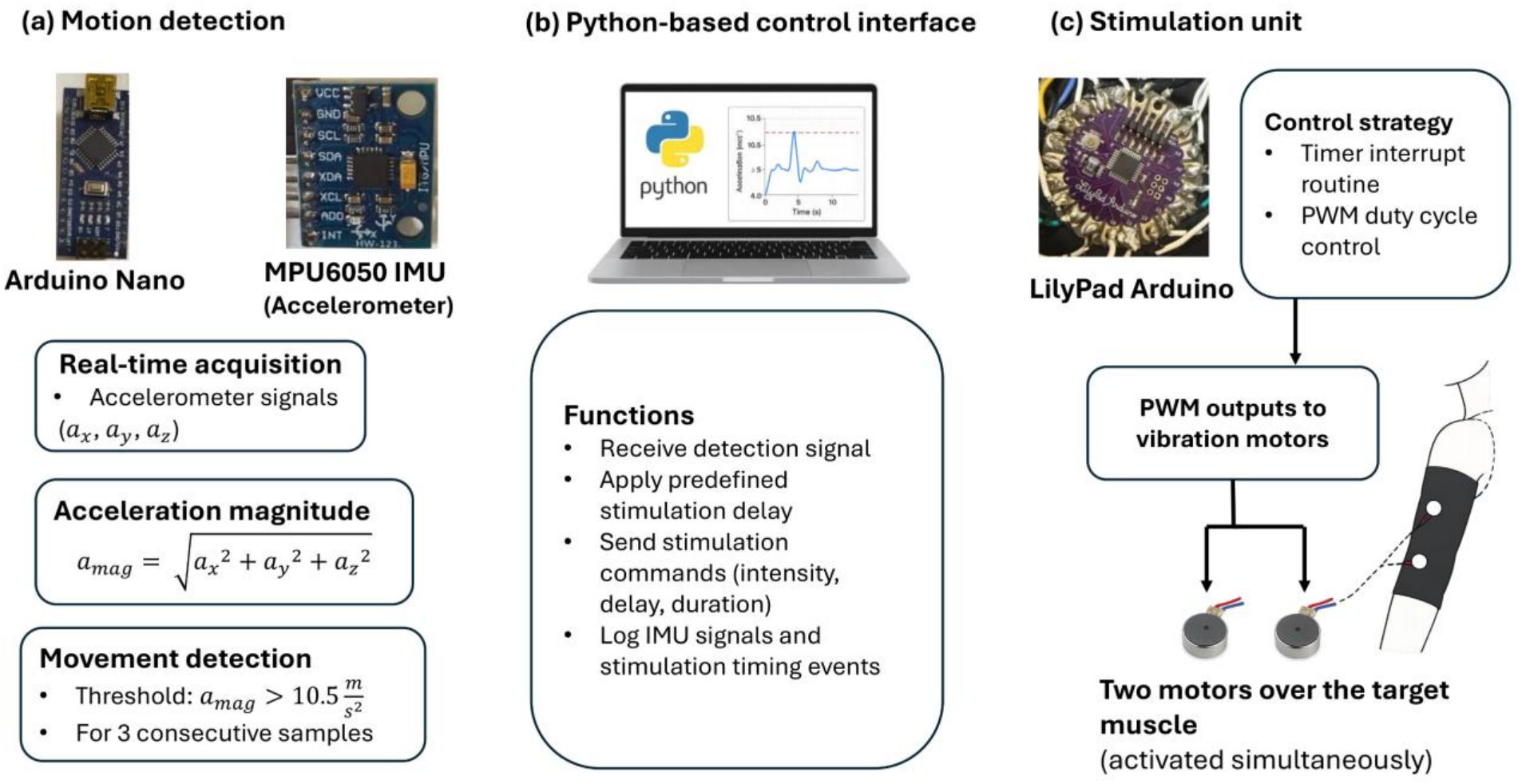
Overview of the Arduino-based vibrotactile stimulation control system. **(a)** Motion-detection unit consisting of an Arduino Nano and MPU6050 inertial measurement unit for real-time acquisition of wrist-acceleration signals and movement-onset detection. **(b)** Python-based control interface that received the movement-detection signal, applied the predefined stimulation onset time, and transmitted the stimulation command. **(c)** Stimulation unit using a LilyPad Arduino to generate pulse-width modulation (PWM) outputs for two vibration motors positioned over the target muscle.

The system continuously acquired three-axis acceleration signals and calculated the resultant acceleration magnitude in real time. Movement onset was detected when the acceleration magnitude exceeded 10.5 m/s² for three consecutive samples. Once movement onset was detected, a signal was transmitted to the host computer. The Python-based interface then applied the predefined stimulation onset time associated with the experimental condition and transmitted the stimulation command to the LilyPad Arduino. A timer-interrupt routine generated pulse-width modulation (PWM) outputs to control motor activation, enabling stable and repeatable vibrotactile stimulation delivery.

### Experimental protocols

#### Experiment 1: Biceps stimulation experiment

Experiment 1 investigated the effects of stimulation timing on reaching kinematics during biceps stimulation. Nine participants completed the protocol, with stimulation delivered at 250, 330, and 480 ms after movement detection. Each participant completed 20 reaching trials per stimulation condition. The order of the stimulation conditions was randomized across participants to reduce potential order and practice effects. No unstimulated baseline condition was included.

#### Experiment 2: Triceps stimulation experiment

Experiment 2 investigated the effects of stimulation timing on reaching kinematics during triceps stimulation. Nine participants completed the protocol, with stimulation delivered at 100, 250, 330, and 480 ms after movement detection. Each participant completed 20 reaching trials per condition, with the stimulation conditions randomized to reduce potential order effects. Five participants also participated in Experiment 1; however, the biceps and triceps protocols were conducted on separate days, resulting in 13 unique participants across the two experiments.

#### Experiment 3: Validation experiment

Experiment 3 was designed to validate selected timing-dependent effects identified in Experiments 1 and 2. Nine participants completed both biceps and triceps stimulation protocols in a single experimental session. The experiment included five conditions: an unstimulated baseline and biceps and triceps stimulation each delivered at 100 and 330 ms after movement detection. Participants completed 20 reaching trials per condition. The 20 baseline trials were collected in two blocks of 10 and combined for analysis. The stimulation conditions were randomized to minimize potential order effects.

### Data acquisition

#### OpenCap data collection

During each experimental session, the OpenCap platform recorded upper-limb motion [27]. Following data collection, OpenCap generated three-dimensional marker trajectories and OpenSim inverse-kinematics outputs for each recorded trial. Marker trajectories included upper-limb landmarks such as the wrist, elbow, and shoulder, while the OpenSim motion files contained time-series joint kinematics derived from the participant-specific scaled musculoskeletal model. These outputs were subsequently used to characterize the forward-reaching movement and compute the kinematic outcome measures described below. Recorded videos were retained for visual verification of motion-capture quality.

#### Accelerometer and stimulation-event data collection

Accelerometer data were collected using the wrist-mounted MPU6050 connected to an Arduino Nano. Three-axis acceleration and gyroscope signals were acquired throughout each experimental session and streamed to a Python-based interface via serial communication. The system was configured at a nominal sampling rate of 100 Hz, with an observed sampling rate of approximately 67 Hz during data collection.

For each recording session, two CSV files were generated. The readings file contained the continuous accelerometer and gyroscope signals, trial identifiers, and Arduino and Python timestamps. The trials file contained one record per trial, including the trial number, participant identifier, stimulation condition, movement-detection time, vibration onset, and vibration offset. Programmed and measured stimulation onset times were also recorded to assess stimulation timing and duration.

To verify stimulation delivery, accelerometer recordings were aligned to movement detection and averaged within each timing condition. Measured vibration onset and offset were compared with the programmed stimulation onset and offset times. Across the tested conditions, vibration duration remained 150 ms, while vibration onset showed a consistent system latency relative to the programmed timing. Timing verification for the 100, 250, 330, and 480 ms conditions is presented in Supplementary Fig. S3.

### Outcome measures

Kinematic outcome measures were extracted from the segmented forward-reaching movement, defined between movement onset and movement offset. Each reach was divided at the time of peak hand speed into an acceleration phase (onset to peak speed) and a deceleration phase (peak speed to movement offset). A total of 15 kinematic outcomes were calculated and categorized into overall movement, acceleration-phase, and deceleration-phase measures.

Hand speed was calculated as the magnitude of the 3D hand velocity vector. Signed tangential acceleration was obtained as the temporal derivative of hand speed, and speed-derived jerk was calculated as the derivative of tangential acceleration.

#### Overall movement measures

Total movement duration was defined as the time between movement onset and offset (t_offset_ − t_onset_). Mean hand speed, mean tangential acceleration, and mean speed-derived jerk were calculated over the complete forward-reaching interval.

#### Acceleration-phase measures

Peak speed was defined as the maximum hand speed during the reach, while time to peak speed represented the interval from movement onset to peak speed (t_peak_ − t_onset_). Mean speed, mean tangential acceleration, and mean speed-derived jerk were calculated over the onset-to-peak interval. Peak acceleration was defined as the maximum positive tangential acceleration during this phase.

#### Deceleration-phase measures

Peak-to-end duration was defined as the interval between peak speed and movement offset (t_offset_ − t_peak_). Mean speed, mean tangential acceleration, and mean speed-derived jerk were calculated over the peak-to-end interval. Minimum acceleration was defined as the most negative tangential acceleration during this phase, representing peak deceleration.

### Data analysis

#### Data preprocessing

To determine an appropriate cutoff frequency for kinematic preprocessing, a residual analysis was performed following the approaches described in [24,28]. Fourteen cutoff frequencies ranging from 2 to 15 Hz were evaluated. For each cutoff frequency, residuals were calculated as the root-mean-square (RMS) differences between unfiltered and filtered three-dimensional hand-position trajectories. Regression-based analysis of the residual curves yielded group-level cutoff estimates of 5.68 and 5.69 Hz for Experiments 1 and 2 pooled together and Experiment 3, respectively, supporting the selection of a common 6-Hz cutoff frequency.

The OpenCap-derived inverse-kinematics outputs (.mot files) were processed using the OpenSim application programming interface (API) and the corresponding session-specific scaled musculoskeletal models. Joint-coordinate trajectories were interpolated onto a uniform time grid and filtered using a second-order Butterworth low-pass filter with the selected 6-Hz cutoff frequency, applied in forward and reverse directions to minimize phase distortion. The filtered coordinates were used to calculate 3D hand position and velocity in the ground reference frame, using the origin of the right-hand segment. Shoulder-flexion trajectories and complete recordings, including the forward-reaching, holding, and return phases, were retained for subsequent movement segmentation. The same preprocessing procedure was applied to all three experiments to ensure consistency in the derived kinematic signals.

#### Movement segmentation

To isolate the forward-reaching phase, each trial was segmented using the processed hand-speed and shoulder-flexion trajectories. Maximum shoulder flexion was first used to restrict the peak-speed search to the forward-reaching portion of the recording, excluding the subsequent holding and return phases. To avoid detecting transient movements at the beginning of the recording, the first 0.5 s was excluded from the peak-speed search. Peak hand speed was then identified within the remaining forward-reaching window.

Movement onset and offset were determined using a threshold corresponding to 10% of peak hand speed. Movement onset was defined as the first sample following the last subthreshold sample preceding peak speed, whereas movement offset was defined as the first sample at or below the threshold following peak speed. Three-dimensional hand-position trajectories were additionally examined to assess whether the detected boundaries were consistent with the expected resting, forward-reaching, holding, and return sequence. Ambiguous or inconsistent detections were flagged for further review using the corresponding kinematic profiles and OpenCap recordings.

The interval between movement onset and offset was retained for subsequent kinematic analysis. An example of the temporal alignment between OpenCap-derived hand speed and wrist-mounted IMU signals, showing the identified movement boundaries and recorded vibration window, is provided in Supplementary Fig. S4. Each segmented reach was divided at peak hand speed to calculate the phase-specific kinematic outcomes described above.

#### Statistical analysis

Statistical analyses were performed using custom Python scripts with SciPy and statsmodels. Trial-level kinematic outcomes were analyzed using linear mixed-effects models (LMMs), with stimulation condition and experimental order as fixed effects and participant as a random intercept to account for repeated measurements. Separate models were fitted for each of the 15 kinematic outcomes and analysis groups using restricted maximum likelihood (REML).

In Experiment 1, planned contrasts evaluated the effects of stimulation timing within the biceps protocol at 250, 330, and 480 ms. In Experiment 2, planned contrasts evaluated stimulation timing effects within the triceps protocol at 100, 250, 330, and 480 ms. In Experiment 3, planned contrasts evaluated stimulation timing effects within each muscle at 100 and 330 ms and compared each stimulation condition with the unstimulated baseline. For each contrast, model-estimated differences, 95% confidence intervals, and two-sided P values were calculated.

Statistical significance was defined as an FDR-adjusted P value (P_adj_) < 0.05. The sample size of nine participants was chosen based on a power analysis to provide 80% power to detect a standardized within-participant effect size of 1.07 (Cohen’s dᶻ) estimated from preliminary data, assuming a two-sided paired t-test with α = 0.05.

#### Robustness and sensitivity analyses

To assess the robustness of the statistical findings, participant-level directional consistency, LOSO, and outlier sensitivity analyses were performed. Participant-level directional consistency was assessed by comparing the direction of each participant’s mean difference between conditions with the corresponding linear mixed-effects model (LMM) estimate. This measure was reported descriptively and was not treated as a separate statistical significance test. LOSO analysis was conducted by sequentially excluding one participant, refitting the affected models, and reapplying BH-FDR correction. Robustness was assessed based on the preservation of statistical significance (P_adj_ < 0.05) and effect direction. Potential outliers were identified separately for each kinematic outcome within each participant and condition using the 1.5 × interquartile range (IQR) criterion. Flagged values were retained in the primary analysis, while the corresponding outcome values were omitted in separate sensitivity models to assess the stability of the findings.

Additional analyses examined whether stimulation timing influenced the occurrence of extreme trials, defined using participant-specific percentile thresholds for different kinematic outcomes. For triceps stimulation in Experiments 2 and 3, extreme trials were defined as those exceeding the participant-specific 75th percentile of peak-to-end duration, calculated from pooled 100- and 330-ms trials within each experiment. The 80th and 90th percentiles were examined as sensitivity thresholds. For biceps stimulation in Experiment 3, extreme trials were defined as those falling below participant-specific 25th-percentile thresholds for peak speed, calculated separately for comparisons of 100-ms stimulation against baseline and 330-ms stimulation. The 20th and 10th percentiles were examined as sensitivity thresholds. The different percentile directions reflect the kinematic outcomes examined: unusually long peak-to-end durations for triceps and unusually low peak speeds for biceps. These exploratory analyses assessed whether stimulation timing influenced the frequency of extreme trials beyond differences in mean kinematic outcomes.

Binary outcomes were analyzed using generalized estimating equations (GEE) to account for within-participant clustering. For each extreme-outcome analysis (triceps and biceps), BH-FDR correction was applied across six GEE comparisons, encompassing the primary percentile threshold and two additional sensitivity thresholds. Additional exploratory analyses included continuous mixed-effects models, participant-level bootstrap and permutation tests, and LOSO sensitivity analyses, as applicable to each experimental comparison. These auxiliary analyses were conducted separately from the primary order-adjusted LMMs and did not include experimental order as a covariate.

## Ethics approval and informed consent

The study was approved by the Institutional Review Board of the University of Colorado Denver under protocol #22-0867. All procedures involving human participants were conducted in accordance with the relevant institutional guidelines and regulations and the Declaration of Helsinki.

## Data availability

The de-identified datasets supporting the findings of this study are publicly available on GitHub (https://github.com/DrWalaaAyyad/vibrotactile-stimulation-reaching-kinematics).

## Code availability

The custom Python scripts used for data processing and statistical analysis are publicly available on GitHub (https://github.com/DrWalaaAyyad/vibrotactile-stimulation-reaching-kinematics).

## Acknowledgements

The authors thank all participants for their time and participation in this study. ChatGPT (OpenAI) was used to assist with English language editing and improve the clarity and readability of the manuscript. All content was reviewed and approved by the authors, who take full responsibility for the final manuscript.

## Author contributions

W.A. contributed to the study design, experimental setup, software development, data collection, data processing, statistical analysis, visualization, and manuscript preparation. K.S. contributed to the experimental design. A.S. contributed to the experimental setup and preliminary data analysis. M.A.B. contributed to the study conception, experimental design, research supervision, interpretation of results, and manuscript revision. All authors reviewed and approved the final manuscript.

