## Supplementary Information for "Effects of vibrotactile stimulation timing on upper-limb reaching kinematics in healthy adults"

*Correspondence to: Walaa Ayyad
Email: walaa.ayyad@ucdenver.edu


### Supplementary Information

#### Supplementary Results S1. Additional analysis of early biceps stimulation in Experiment 3

To further examine the effects of early biceps stimulation in Experiment 3, we evaluated the occurrence of unusually low peak-speed reaches using participant-specific percentile thresholds, as described in the Robustness and Sensitivity Analyses section.

At the 25th-percentile threshold, 27.8% of reaches during 100 ms stimulation were classified as extreme low peak-speed compared with 22.2% during baseline (OR = 1.35, 95% CI [0.53, 3.40], $P = 0.5288$, $P_{adj} = 0.7299$). When 100 ms was compared with 330 ms, 28.9% versus 21.1% of reaches were classified as extreme low peak-speed (OR = 1.52, 95% CI [0.62, 3.73], $P = 0.3623$, $P_{adj} = 0.7299$). Five of nine participants showed a greater proportion of extreme low peak-speed reaches at 100 ms than at 330 ms.

At the 20th-percentile threshold, extreme low peak-speed reaches occurred in 21.7% of trials at 100 ms compared with 18.3% during baseline (OR = 1.23, 95% CI [0.55, 2.74], $P = 0.6083$, $P_{adj} = 0.7299$). Compared with 330 ms, the proportions were 23.3% and 16.7%, respectively (OR = 1.52, 95% CI [0.57, 4.07], $P = 0.4034$, $P_{adj} = 0.7299$).

At the 10th-percentile threshold, extreme low peak-speed reaches occurred in 9.4% of trials at 100 ms compared with 10.6% during baseline (OR = 0.88, 95% CI [0.40, 1.97], $P = 0.7623$, $P_{adj} = 0.7623$). Compared with 330 ms, the proportions were 12.8% and 7.2%, respectively (OR = 1.88, 95% CI [0.66, 5.37], $P = 0.2370$, $P_{adj} = 0.7299$). None of the extreme-trial comparisons reached statistical significance after FDR correction.

The primary order-adjusted linear mixed-effects model showed that peak speed at 100 ms was significantly lower than at 330 ms (estimated difference = −0.075 m/s, 95% CI [−0.117, −0.033], $P = 0.0005$, $P_{adj} = 0.0010$), whereas peak speed at 100 ms did not differ significantly from baseline (estimated difference = −0.013 m/s, 95% CI [−0.054, 0.029], $P = 0.5444$, $P_{adj} = 0.6222$).

Participant-level mean-difference analyses were also nonsignificant. For 100 ms versus baseline, the mean paired difference was −0.0043 m/s (bootstrap 95% CI [−0.0757, 0.0567], $P = 0.9136$,

$P_{adj}$ = 0.9136). For 100 ms versus 330 ms, the mean paired difference was −0.0365 m/s (bootstrap 95% CI [−0.1028, 0.0417], $P = 0.3453$, $P_{adj} = 0.9136$).

At the participant-level 25th-percentile analysis, no significant differences were observed. The mean paired difference for 100 ms versus baseline was 0.0059 m/s (bootstrap 95% CI [−0.0702, 0.0825], $P = 0.9042$, $P_{adj} = 0.9136$), whereas the difference for 100 ms versus 330 ms was −0.0241 m/s (bootstrap 95% CI [−0.0955, 0.0598], $P = 0.5710$, $P_{adj} = 0.9136$).

Overall, the exploratory extreme-trial and participant-level sensitivity analyses did not identify statistically significant differences after FDR correction. Although the primary mixed-effects model identified lower peak speed at 100 ms than at 330 ms, these supplementary analyses did not establish a consistent increase in extremely low-speed reaches or a reduction in peak speed relative to unstimulated baseline reaching.

### Supplementary Results S2. Additional kinematic and extreme slow-reach analyses of triceps stimulation

#### *Additional kinematic outcomes*

Time to peak speed (the interval from movement onset to peak hand speed) showed a similar directional pattern for triceps stimulation in Experiments 2 and 3, with longer times at 100 ms than at 330 ms stimulation. In Experiment 2, time to peak speed was significantly longer at 100 ms than at 330 ms (estimated difference = 0.0224 s, 95% CI [0.0049, 0.0399], $P = 0.0120$, $P_{adj} = 0.0288$). In Experiment 3, the corresponding difference was smaller and not statistically significant (estimated difference = 0.0082 s, 95% CI [−0.0054, 0.0218], $P = 0.2362$, $P_{adj} = 0.5697$).

Total movement duration was slightly shorter at 100 ms than at 330 ms for triceps stimulation in Experiments 2 and 3, but neither comparison was statistically significant. In Experiment 2, the estimated difference was −0.0076 s (95% CI [−0.0335, 0.0183], $P = 0.5659$, $P_{adj} = 0.6174$). Similarly, Experiment 3 showed an estimated difference of −0.0202 s (95% CI [−0.0465, 0.0061], $P = 0.1321$, $P_{adj} = 0.2642$). Detailed planned contrasts, participant-level directional support, and LOSO robustness results for Experiments 2 and 3 are provided in Supplementary Table S2.

#### *Extreme slow-reach sensitivity analyses*

To further examine the effects of triceps stimulation timing on movement deceleration, we evaluated the occurrence of unusually prolonged peak-to-end durations using participant-specific percentile thresholds, as described in the Robustness and Sensitivity Analyses section.

At the 75th-percentile threshold, 28.3% of reaches during 330 ms stimulation were classified as extreme slow reaches compared with 19.6% during 100 ms stimulation in Experiment 2 (OR = 1.63, 95% CI [0.59, 4.53], $P = 0.3503$, $P_{adj} = 0.5255$). In Experiment 3, the corresponding proportions were 27.8% and 19.4% (OR = 1.59, 95% CI [1.01, 2.51], $P = 0.0451$, $P_{adj} = 0.2709$). Although the Experiment 3 comparison reached nominal significance, neither experiment showed a statistically significant difference after FDR correction.

At the 80th-percentile threshold, extreme slow reaches occurred in 22.8% of trials at 330 ms compared with 16.8% at 100 ms in Experiment 2 (OR = 1.46, 95% CI [0.48, 4.42], $P = 0.5029$, $P_{adj} = 0.6035$). In Experiment 3, the corresponding proportions were 23.3% and 15.6% (OR = 1.65, 95% CI [0.88, 3.09], $P = 0.1161$, $P_{adj} = 0.3484$).

At the 90th-percentile threshold, 9.4% of reaches at 330 ms were classified as extreme slow reaches compared with 8.4% at 100 ms in Experiment 2 (OR = 1.14, 95% CI [0.50, 2.61], $P = 0.7481$, $P_{adj} = 0.7481$). In Experiment 3, the corresponding proportions were 10.6% and 6.7% (OR = 1.65, 95% CI [0.70, 3.90], $P = 0.2523$, $P_{adj} = 0.5047$). None of the six extreme-trial comparisons remained statistically significant after FDR correction.

Participant-level sensitivity analyses were also nonsignificant. In Experiment 2, the mean paired difference in peak-to-end duration between 330 and 100 ms was 0.0318 s (bootstrap 95% CI [−0.0145, 0.0822], permutation $P = 0.2823$, $P_{adj} = 0.3764$). In Experiment 3, the corresponding difference was 0.0264 s (bootstrap 95% CI [−0.0118, 0.0597], $P = 0.2086$, $P_{adj} = 0.3764$).

Participant-level 75th-percentile analyses similarly showed no significant differences. In Experiment 2, the mean paired difference was 0.0204 s (bootstrap 95% CI [−0.0453, 0.0844], $P = 0.5627$, $P_{adj} = 0.5627$). In Experiment 3, the corresponding difference was 0.0321 s (bootstrap 95% CI [−0.0127, 0.0750], $P = 0.2004$, $P_{adj} = 0.3764$).

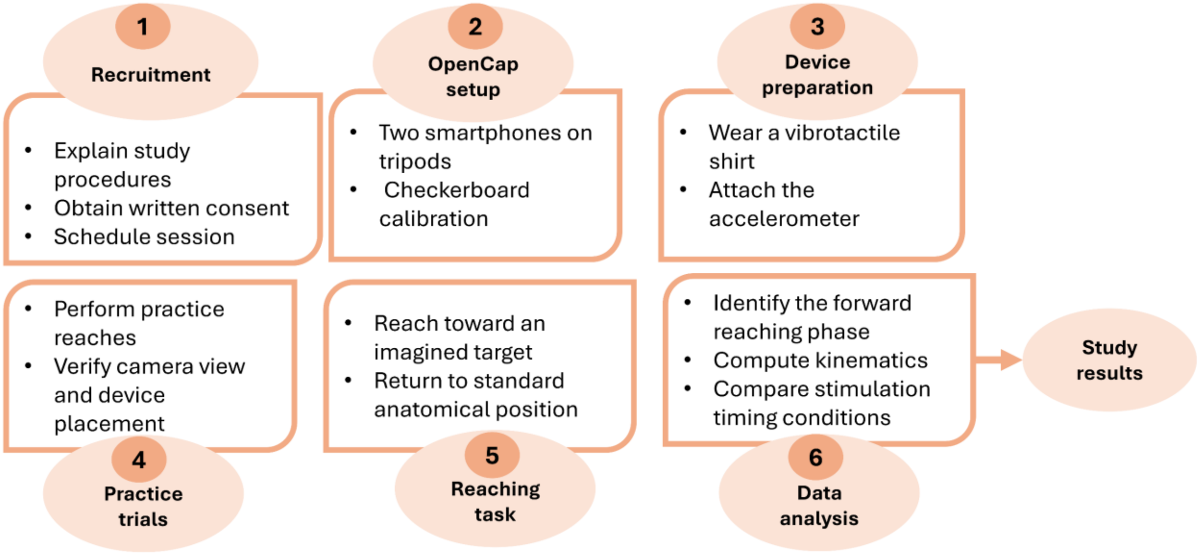


**Supplementary Fig. S1. Overview of the study design.** The study workflow included six steps: **(1)** recruitment, including explanation of the study procedures, obtaining written informed consent, and scheduling the experimental session. **(2)** OpenCap setup using two smartphones mounted on tripods with checkerboard-based camera calibration. **(3)** Device preparation involving the vibrotactile shirt and wrist accelerometer. **(4)** Practice trials to verify camera view and device placement. **(5)** the reaching task, during which participants reached toward an imagined target, held the position for approximately three seconds, and returned to the standard anatomical position. **(6)** Data analysis to identify the forward-reaching phase, compute kinematic outcomes, and compare stimulation timing conditions.

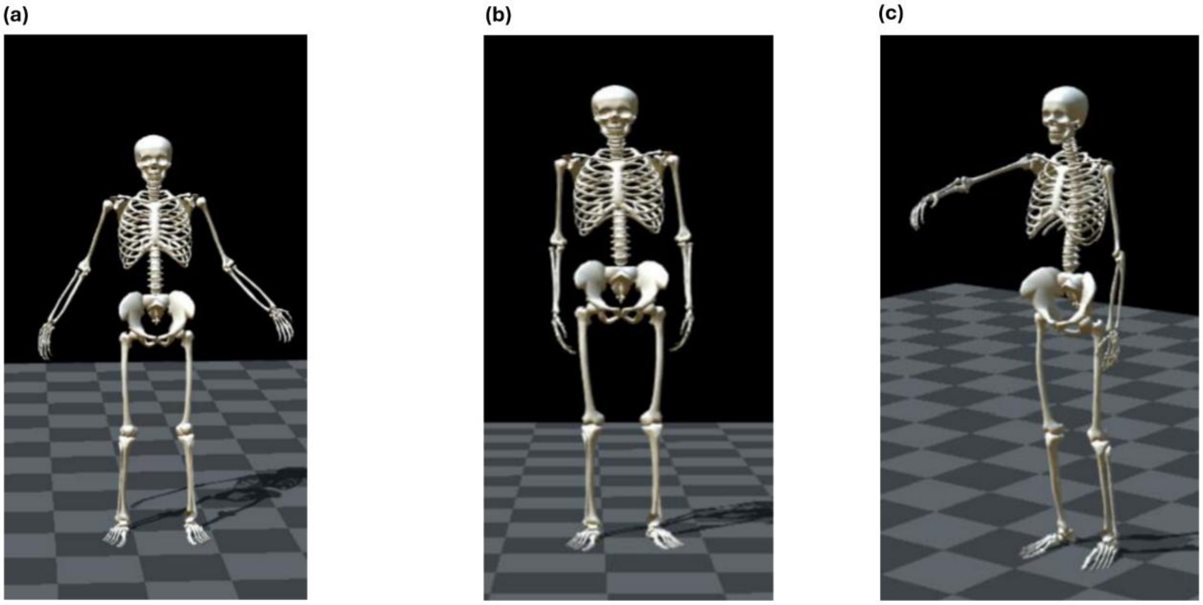


**Supplementary Fig. S2. OpenCap-based body postures and reaching positions used during the experimental task. (a)** Neutral standing position used for musculoskeletal-model calibration. **(b)** Standard anatomical starting position before initiation of the reaching movement. **(c)** Forward-reaching position, in which the participant extended the right arm toward the target, held the reached position for approximately three seconds, and then returned to the starting position.

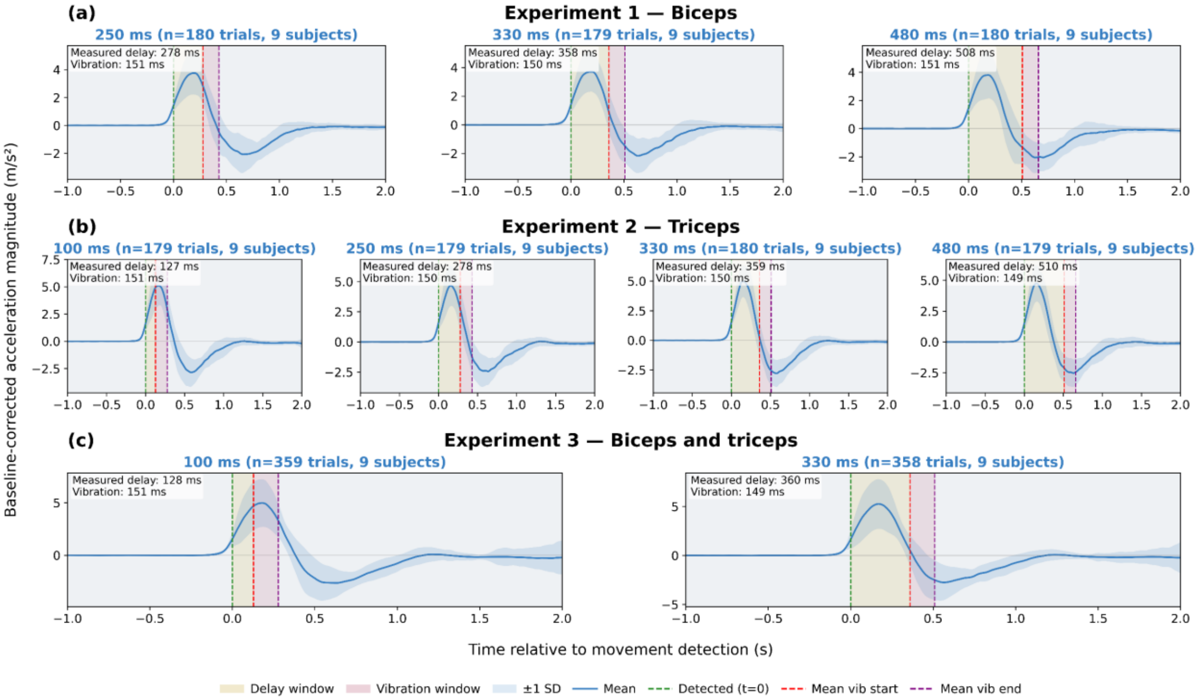


**Supplementary Fig. S3. Verification of vibrotactile stimulation timing and duration.** Baseline-corrected wrist-acceleration magnitude was aligned to movement detection ($t = 0$) and averaged across trials for each programmed stimulation onset time. **(a)** Experiment 1 biceps stimulation at 250, 330, and 480 ms. **(b)** Experiment 2 triceps stimulation at 100, 250, 330, and 480 ms. **(c)** Experiment 3 (pooled trials from separate biceps and triceps stimulation conditions) at 100 and 330 ms. Solid blue lines indicate the mean acceleration magnitude, and shaded blue regions indicate ±1 SD. The green dashed line indicates movement detection, the red dashed line indicates the mean measured vibration onset, and the purple dashed line indicates the mean measured vibration offset. Shaded regions indicate the delay window and the measured vibration window.

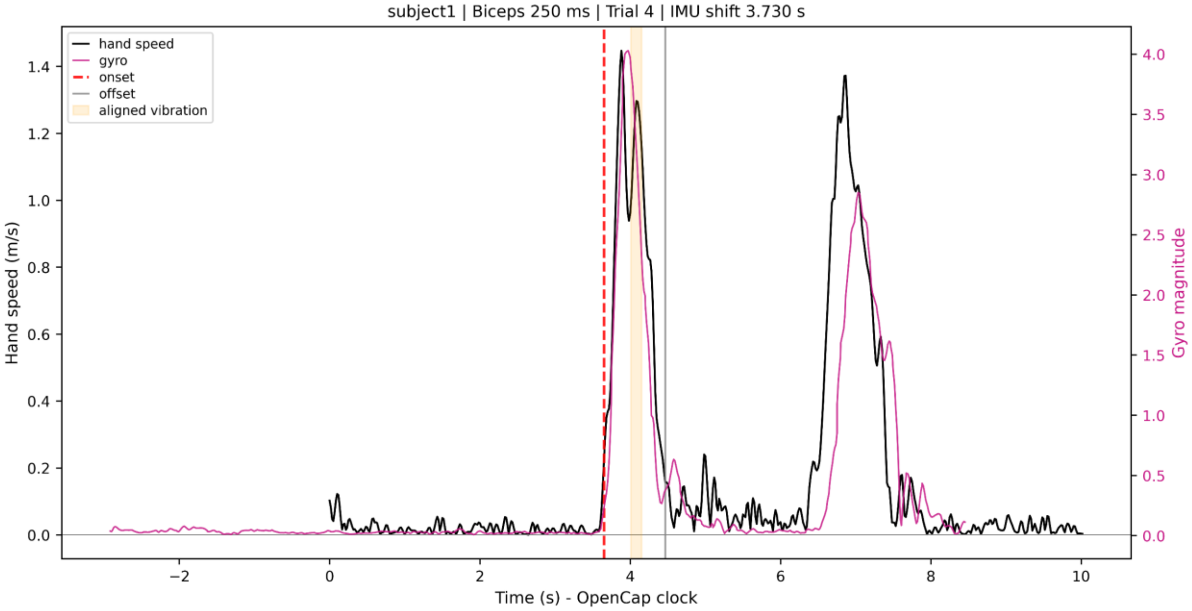


**Supplementary Fig. S4. Example alignment of OpenCap hand-speed and IMU signals for a single reaching trial.** The OpenCap-derived hand-speed profile (black) and wrist-mounted IMU gyroscope magnitude (magenta) are shown after temporal alignment. The dashed red line indicates the detected movement onset, the gray vertical line indicates movement offset, and the shaded region denotes the recorded vibration window. This alignment procedure was used to associate stimulation timing recorded by the IMU system with the corresponding OpenCap kinematic data.

### Supplementary Table S1. Detailed planned contrasts for biceps kinematic outcomes

| Outcome | Comparison (A vs B) | Estimate (A − B) | 95% CI | P | $P_{adj}$ | Participant directional consistency | LOSO retention |
|---|---|---|---|---|---|---|---|
| **Biceps — Experiment 1** | | | | | | | |
| Peak speed | 250 vs 330 | 0.000 m/s | [−0.034, 0.035] | 0.9837 | 0.9837 | 5/9 | — |
| | 250 vs 480 | −0.007 m/s | [−0.042, 0.027] | 0.6802 | 0.7421 | 5/9 | — |
| | 330 vs 480 | −0.008 m/s | [−0.042, 0.027] | 0.6671 | 0.7421 | 5/9 | — |
| Peak-to-end duration | 250 vs 330 | 0.018 s | [−0.011, 0.048] | 0.2292 | 0.3438 | 7/9 | — |
| | 250 vs 480 | −0.061 s | [−0.091, −0.031] | <0.0001 | 0.0002 | 7/9 | 9/9 |
| | 330 vs 480 | −0.079 s | [−0.109, −0.049] | <0.0001 | <0.0001 | 8/9 | 9/9 |
| Total movement duration | 250 vs 330 | 0.013 s | [−0.017, 0.042] | 0.3890 | 0.4667 | 6/9 | — |
| | 250 vs 480 | −0.036 s | [−0.065, −0.006] | 0.0170 | 0.0409 | 6/9 | 6/9 |
| | 330 vs 480 | −0.049 s | [−0.078, −0.019] | 0.0012 | 0.0037 | 8/9 | 9/9 |
| **Biceps — Experiment 3** | | | | | | | |
| Peak speed | 100 vs baseline | −0.013 m/s | [−0.054, 0.029] | 0.5444 | 0.6222 | 4/9 | — |
| | 330 vs baseline | 0.062 m/s | [0.020, 0.104] | 0.0036 | 0.0049 | 6/9 | 7/9 |
| | 100 vs 330 | −0.075 m/s | [−0.117, −0.033] | 0.0005 | 0.0010 | 7/9 | 8/9 |
| Peak-to-end duration | 100 vs baseline | −0.004 s | [−0.029, 0.021] | 0.7601 | 0.7601 | 4/9 | — |
| | 330 vs baseline | −0.040 s | [−0.065, −0.014] | 0.0025 | 0.0099 | 6/9 | 7/9 |
| | 100 vs 330 | 0.036 s | [0.010, 0.061] | 0.0068 | 0.0181 | 6/9 | 6/9 |
| Total movement duration | 100 vs baseline | 0.008 s | [−0.018, 0.034] | 0.5444 | 0.5444 | 5/9 | — |
| | 330 vs baseline | −0.046 s | [−0.072, −0.019] | 0.0008 | 0.0020 | 7/9 | 7/9 |
| | 100 vs 330 | 0.054 s | [0.027, 0.080] | <0.0001 | 0.0003 | 7/9 | 9/9 |
| Minimum acceleration | 100 vs baseline | 0.070 $m/s^2$ | [−0.473, 0.613] | 0.8000 | 0.9143 | 6/9 | — |
| | 330 vs baseline | −0.958 $m/s^2$ | [−1.506, −0.409] | 0.0006 | 0.0008 | 6/9 | 9/9 |
| | 100 vs 330 | 1.028 $m/s^2$ | [0.475, 1.580] | 0.0003 | 0.0005 | 8/9 | 9/9 |

**Note:** Effect estimates are reported as condition A minus condition B (A − B), with corresponding 95% confidence intervals (CI). Raw P values and BH-FDR P values ($P_{adj}$) are reported. BH-FDR adjustment was applied across the planned contrasts for each kinematic outcome. Participant directional consistency indicates the number of participants whose within-subject condition differences agreed in direction with the model-estimated effect. LOSO retention indicates the number of model refits that remained FDR-significant ($P_{adj} < 0.05$) and preserved the original effect direction. LOSO retention is reported only for FDR-significant full-data comparisons; a dash (—) indicates a comparison that was not significant after FDR correction. All statistical tests were two-sided.

### Supplementary Table S2. Detailed planned contrasts for triceps kinematic outcomes

| Outcome | Comparison (A vs B) | Estimate (A − B) | 95% CI | P | $P_{adj}$ | Participant directional consistency | LOSO retention |
|---|---|---|---|---|---|---|---|
| **Triceps — Experiment 2** | | | | | | | |
| Peak-to-end duration | 100 vs 250 | −0.023 s | [−0.052, 0.006] | 0.1190 | 0.2040 | 5/9 | — |
| | 100 vs 330 | −0.030 s | [−0.059, −0.001] | 0.0422 | 0.1012 | 5/9 | — |
| | 100 vs 480 | −0.028 s | [−0.057, 0.001] | 0.0557 | 0.1113 | 4/9 | — |
| | 250 vs 330 | −0.007 s | [−0.036, 0.022] | 0.6418 | 0.7702 | 5/9 | — |
| | 250 vs 480 | −0.005 s | [−0.034, 0.024] | 0.7254 | 0.7913 | 5/9 | — |
| | 330 vs 480 | 0.002 s | [−0.027, 0.031] | 0.9081 | 0.9081 | 5/9 | — |
| Peak speed | 100 vs 250 | 0.088 m/s | [0.050, 0.125] | <0.0001 | <0.0001 | 8/9 | 9/9 |
| | 100 vs 330 | 0.074 m/s | [0.037, 0.111] | <0.0001 | 0.0003 | 6/9 | 8/9 |
| | 100 vs 480 | 0.108 m/s | [0.071, 0.145] | <0.0001 | <0.0001 | 7/9 | 9/9 |
| | 250 vs 330 | −0.014 m/s | [−0.051, 0.024] | 0.4699 | 0.6265 | 5/9 | — |
| | 250 vs 480 | 0.020 m/s | [−0.017, 0.058] | 0.2805 | 0.4208 | 6/9 | — |
| | 330 vs 480 | 0.034 m/s | [−0.003, 0.071] | 0.0712 | 0.1221 | 5/9 | — |
| Minimum tangential acceleration | 100 vs 250 | −1.362 $m/s^2$ | [−1.822, −0.901] | <0.0001 | <0.0001 | 7/9 | 9/9 |
| | 100 vs 330 | −1.771 $m/s^2$ | [−2.230, −1.312] | <0.0001 | <0.0001 | 7/9 | 9/9 |
| | 100 vs 480 | −1.331 $m/s^2$ | [−1.790, −0.871] | <0.0001 | <0.0001 | 7/9 | 9/9 |
| | 250 vs 330 | −0.409 $m/s^2$ | [−0.870, 0.052] | 0.0822 | 0.1096 | 5/9 | — |
| | 250 vs 480 | 0.031 $m/s^2$ | [−0.429, 0.491] | 0.8946 | 0.8946 | 5/9 | — |
| | 330 vs 480 | 0.440 $m/s^2$ | [−0.020, 0.900] | 0.0606 | 0.0970 | 4/9 | — |
| Time to peak speed | 100 vs 250 | −0.005 s | [−0.023, 0.012] | 0.5584 | 0.6701 | 5/9 | — |
| | 100 vs 330 | 0.022 s | [0.005, 0.040] | 0.0120 | 0.0288 | 7/9 | 4/9 |
| | 100 vs 480 | 0.001 s | [−0.016, 0.019] | 0.8905 | 0.8905 | 5/9 | — |
| | 250 vs 330 | 0.028 s | [0.010, 0.045] | 0.0020 | 0.0082 | 6/9 | 6/9 |
| | 250 vs 480 | 0.006 s | [−0.011, 0.024] | 0.4691 | 0.6255 | 5/9 | — |
| | 330 vs 480 | −0.021 s | [−0.039, −0.004] | 0.0178 | 0.0340 | 7/9 | 4/9 |
| Total movement duration | 100 vs 250 | −0.028 s | [−0.054, −0.002] | 0.0336 | 0.0671 | 6/9 | — |
| | 100 vs 330 | −0.008 s | [−0.034, 0.018] | 0.5659 | 0.6174 | 5/9 | — |
| | 100 vs 480 | −0.027 s | [−0.053, −0.001] | 0.0417 | 0.0715 | 5/9 | — |
| | 250 vs 330 | 0.021 s | [−0.005, 0.047] | 0.1210 | 0.1815 | 4/9 | — |
| | 250 vs 480 | 0.001 s | [−0.025, 0.027] | 0.9258 | 0.9258 | 4/9 | — |
| | 330 vs 480 | −0.019 s | [−0.045, 0.007] | 0.1435 | 0.1914 | 5/9 | — |
| **Triceps — Experiment 3** | | | | | | | |
| Peak-to-end duration | 100 vs Baseline | −0.016 s | [−0.041, 0.009] | 0.2155 | 0.3447 | 6/9 | — |
| | 330 vs Baseline | 0.012 s | [−0.013, 0.038] | 0.3392 | 0.4014 | 4/9 | — |
| | 100 vs 330 ms | −0.028 s | [−0.054, −0.003] | 0.0283 | 0.0566 | 7/9 | — |
| Peak speed | 100 vs Baseline | −0.104 m/s | [−0.145, −0.062] | <0.0001 | <0.0001 | 4/9 | 8/9 |
| | 330 vs Baseline | −0.001 m/s | [−0.042, 0.040] | 0.9640 | 0.9640 | 2/9 | — |
| | 100 vs 330 | −0.103 m/s | [−0.144, −0.061] | <0.0001 | <0.0001 | 7/9 | 9/9 |

| Outcome | Comparison (A vs B) | Estimate (A − B) | 95% CI | P | $P_{adj}$ | Participant directional consistency | LOSO retention |
|---|---|---|---|---|---|---|---|
| Minimum acceleration | 100 vs Baseline | 1.447 $m/s^2$ | [0.905, 1.990] | <0.0001 | <0.0001 | 7/9 | 8/9 |
| | 330 vs Baseline | 0.016 $m/s^2$ | [−0.528, 0.559] | 0.9550 | 0.9550 | 3/9 | — |
| | 100 vs 330 | 1.432 $m/s^2$ | [0.888, 1.975] | <0.0001 | <0.0001 | 8/9 | 9/9 |
| Time to peak speed | 100 vs Baseline | 0.007 s | [−0.006, 0.021] | 0.2853 | 0.5697 | 6/9 | — |
| | 330 vs Baseline | −0.001 s | [−0.014, 0.013] | 0.9067 | 0.9067 | 5/9 | — |
| | 100 vs 330 | 0.008 s | [−0.005, 0.022] | 0.2362 | 0.5697 | 5/9 | — |
| Total movement duration | 100 vs Baseline | −0.009 s | [−0.035, 0.018] | 0.5195 | 0.5444 | 5/9 | — |
| | 330 vs Baseline | 0.012 s | [−0.015, 0.038] | 0.3885 | 0.5180 | 3/9 | — |
| | 100 vs 330 | −0.020 s | [−0.046, 0.006] | 0.1321 | 0.2642 | 7/9 | — |

**Note.** Estimates are model-adjusted condition A minus condition B; confidence intervals are 95%. P denotes the raw two-sided P value and $P_{adj}$ denotes Benjamini–Hochberg FDR-adjusted P value (adjustment across the planned contrasts for each kinematic outcome). Participant directional consistency is the number of participants whose condition-mean difference agrees with the model effect direction. LOSO retention is the number of leave-one-subject-out fits preserving FDR significance ($P_{adj} < 0.05$) and effect direction; shown only when the full-data comparison was FDR-significant (otherwise —). Experiments 2 and 3 each included nine participants in the triceps stimulation protocol. Experiment 2 included six within-triceps timing contrasts per outcome, while Experiment 3 included two triceps-versus-baseline contrasts and one within-triceps timing contrast per outcome.
